# Opioid responsive inhibitory neurons control the breath cycle

**DOI:** 10.64898/2026.12.01.770349

**Authors:** Jeehaeh Do, YoonJeung Chang, Darya Hajimousa, Arim Hong, Emma Babaian, Susanna Bradbury, Rayna Newton, Karen Huang, Grégory Scherrer, Lief Fenno, Kevin Yackle

## Abstract

Each day we automatically breathe ∼20,000 times. This arises from a brainstem pacemaker, and since its discovery^1^, the neurons and interactions within that compose the subconscious rhythm remain elusive^2–4^. Consequently, the mechanisms for pharmacological and pathological insults that suppress breathing are poorly resolved. Here, we characterized the impact of opioids on the pacemaker and then leveraged this understanding to discover an unexpected essential role for a subclass of opioid-sensitive inhibitory neurons in pacing breathing. We combine optogenetic manipulations with *in vivo* electrophysiology to find that these neurons are active during inspiration and function to switch off expiration. Furthermore, we map the anatomical scaffold for this system. This upends the current notion that inhibitory neurons are dispensable^3,5–7^ and supports a model where reciprocal interactions between inspiration and expiration gate the breath cycle^8^. Thus, we have identified a key cellular and circuit mechanism that not only explains how opioids depress breathing, but also how a subconscious breathing rhythm is formed *in vivo*. Our findings lay the foundation to dissect how the brain and body engage the breathing oscillator to sculpt unique behavioral and physiologically driven rhythms, like sleep and hypoxia, and how it breaks down in breathing disorders.

## Main

Breathing is an ever present, automatic, and effortless movement that is our first and last action. The subconscious rhythm and precise coordination of inspiratory and expiratory muscles is produced by several discrete collections of neurons in the brainstem pons and medulla^2,4^. Decades of work have focused on one of the groups containing several hundred excitatory neurons in the medullary preBötzinger Complex^3–8^, preBötC, establishing a model for them as the core rhythm-generating element^1,5,9–13^. In this case, the biophysical properties of the neurons combined with their recurrent feedforward excitatory connections emerge a stable rhythm^3,14–16^. Consequently, it is presumed that the interconnected inhibitory neurons are not necessary to compose the breathing rhythm but instead serve to modulate the speed and depth by gating activity of the excitatory network^3,5–7,17^. However, the exclusivity of this excitatory kernel model has yet to be sufficiently tested *in vivo* because no approach has been developed to selectively access and modulate the inhibitory cell types that are functionally relevant to the rhythm^8,18^. We reasoned that opioid pharmacology might enable such an approach. Potent opioids suppress breathing through the µ-opioid receptor^19^ (MOR, encoded by *Oprm1*), producing opioid-induced respiratory depression (OIRD)^20^. Despite broad MOR expression throughout the body and brain^21^, this depression arises primarily from acting on the preBötC, where MOR is expressed in only a subset of the excitatory and inhibitory neurons^22–24^. We hypothesized that a focused study on these molecularly defined subclasses of neurons in the preBötC, in particular the MOR-expressing inhibitory neurons, would reveal not only new insights into OIRD, but also how the subconscious breathing is formed.

### OIRD is mediated by MOR^+^Vgat^+^ and MOR^+^Vglut2^+^ preBötC neurons

The capability of opioids to make breathing slow and shallow (OIRD) substantially depends upon MOR expression in the preBötC as selective MOR deletion decreases OIRD by ∼50%^22^. We assessed which neurons in the adult preBötC express MOR in two ways. First, we performed MOR immunohistochemistry in *Slc32a1^Cre^;ROSA-LSL-Sun1::eGFP* and *Slc17a6^Cre^;ROSA-LSL-Sun1::eGFP* mice and found MOR protein expression in both inhibitory (Vgat^+^) and excitatory (Vglut2^+^) neurons (Fig. 1a-b). Second, we performed single-molecule mRNA fluorescence *in situ* hybridization (smFISH, using RNAscope) for *Oprm1* and *Slc32a1* transcripts in *Slc17a6^Cre^;ROSA-LSL-Sun1::eGFP* which, consistently, determined that MOR expressing preBötC neurons are a subset of both the excitatory and inhibitory neurons within (Fig. 1c). Of the *Oprm1^+^*neurons, 74% are excitatory and 26% inhibitory, and 43% of the excitatory and 21% of the inhibitory neurons are *Oprm1^+^* (n=3) (Fig. 1d). Given the substantial number of *Oprm1^+^* excitatory and inhibitory preBötC neurons, we sought to determine if one or both is necessary for OIRD.

**Figure 1.**
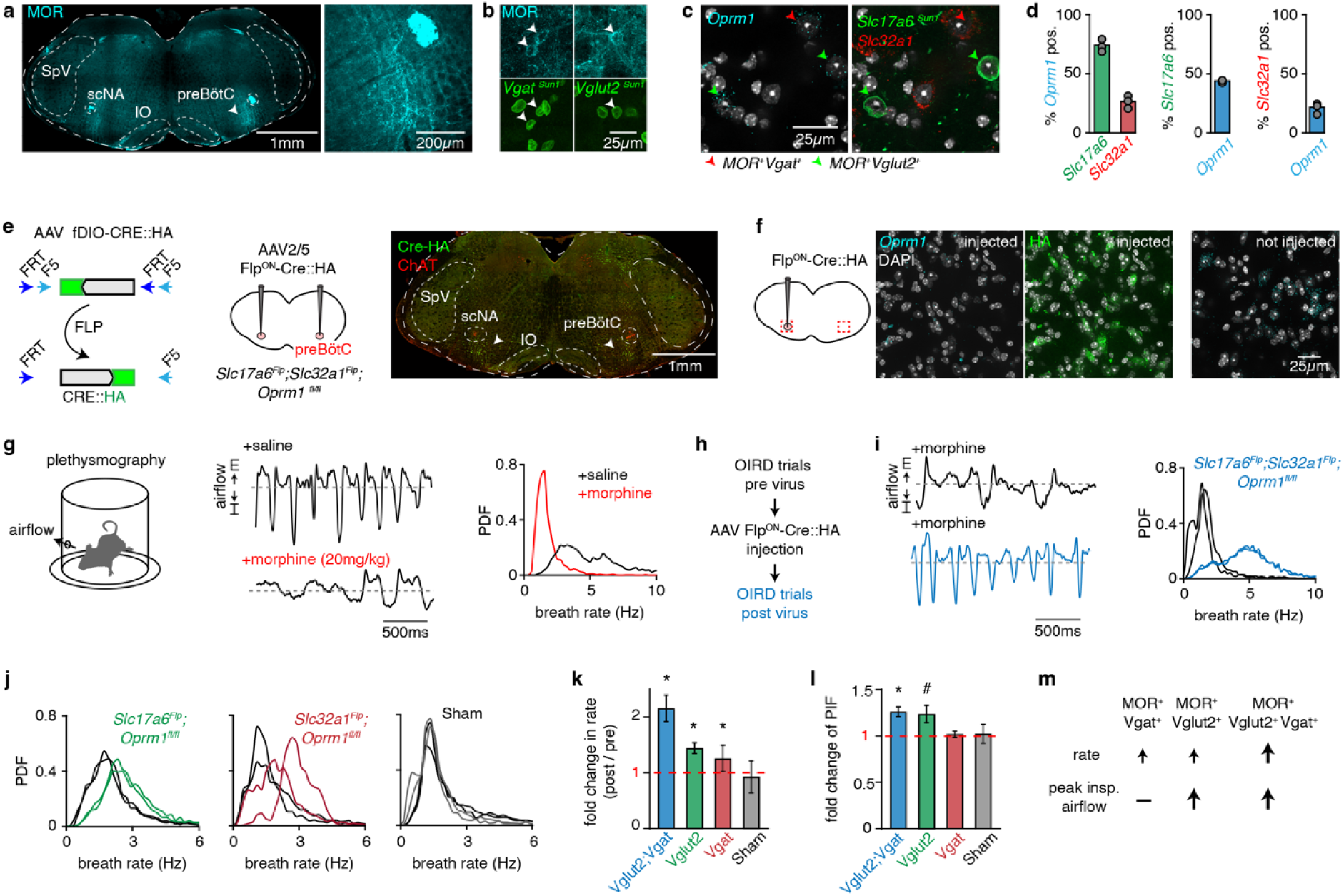
Opioids depress breathing via the subset of preBötC inhibitory and excitatory that express the µ-opioid receptor. **a.** µ-opioid receptor (MOR) protein expression in a coronal section of the medullary brainstem containing the preBötCs. Anatomical markers - SpV, spinal trigeminal tract. scNA, semicompact Nucleus Ambiguus. **b.** MOR protein expression in double mutant *Slc32a1^Cre^* and *ROSA-LSL-Sun1::eGFP* or *Slc17a6^Cre^* and *ROSA-LSL-Sun1::eGFP*. Vgat or Vglut2 neurons have green nuclei. Arrow indicates MOR^+^ neuron. **c.** RNAscope within the preBötC for *Oprm1* and *Slc32a1* in *Slc17a6^Cre^*;*ROSA-LSL-Sun1::eGFP* mice. Green arrow, MOR^+^Vglut2^+^ neuron. Red arrow, MOR^+^Vgat^+^ neuron. **d.** Quantification of RNAscope. 79.7% vs 26.3% of MOR^+^ are Vglut2^+^ or Vgat^+^. 43.3% of Vglut2^+^ are MOR^+^. 21.1% of Vgat^+^ are MOR^+^. N=3. **e.** AAV schematic showing Flp dependent expression of Cre-HA (Flp^ON^-Cre::HA) injection into preBötC of *Slc17a6^Flp^*; *Slc32a1^Flp^*;*Oprm1^fl/fl^* mice. Coronal section with preBötC’s stained for HA and Choline Acetyl Transferase (ChAT). **f.** Validation of viral dependent *Oprm1* deletion. Unilateral Flp^ON^-Cre::HA injection with RNAscope for *Oprm1* and HA immunostain. **g.** Example breathing plethysmography recordings after intraperitoneal injection or saline or morphine (20mg/kg). Probability density function of instantaneous breath rate (Hz) for two trials of saline or morphine injection showing opioid depression of breathing (OIRD). **h.** Experimental strategy to measure OIRD before and after *Oprm1* deletion in Vglut2^+^ and Vgat^+^ preBötC neurons. **i.** Example breathing traces and probability density function of instantaneous breath rate in two trials of morphine before and after Oprm1 deletion in *Slc17a6^Flp^; Slc32a1^Flp^;Oprm1^fl/fl^* mice with bilateral Flp^ON^-Cre::HA preBötC injection. **j.** As in **i**. *Oprm1* deletion in *Slc17a6^Flp^; Oprm1^fl/fl^*, *Slc32a1^Flp^;Oprm1^fl/fl^*, or sham injected mice. **k-l.** Fold change in breath rate (breaths/min, BPM) and peak inspiratory airflow (PIF) in morphine for each genotype (Wilcoxon matched-pairs signed-rank test, *p<0.05; N=7, 7, 8, 7 mice). *Slc17a6^Flp^;Slc32a1^Flp^;Oprm1^fl/fl^*: 2.16±0.22 (*p=0.016) and 1.26±0.05 (*p=0.016, mean±SEM for BPM and PIF) *Slc17a6^Flp^*; *Oprm1^fl/fl^*: 1.44±0.09 (*p =0.031) and 1.24±0.09 (p=0.078), *Slc32a1^Flp^*;*Oprm1^fl/fl^*: 1.24±0.09 (\**p*=0.02) and 1.01±0.04, *S*ham: 0.9±0.1 and 1.0±0.1. **m.** Summary showing the contribution of MOR^+^Vgat^+^ and MOR^+^Vglut2^+^ neurons to breathing.

We designed an intersectional genetic and viral strategy to delete the *Oprm1* gene from either the preBötC Vgat^+^, Vglut2^+^, or both Vgat^+^ and Vglut2^+^ neurons. We generated an adeno-like associated virus that expresses Cre recombinase fused with a hemagglutinin tag (Cre-HA) after Flp mediated recombination (AAV-fDIO-Cre::HA, also described as AAV-Fon-Cre) and injected the preBötCs of adult mice with the genotypes *Slc32a1^Flp^;Oprm1^fl/fl^*, *Slc17a6^Flp^;Oprm1^fl/fl^*, or *Slc32a1^Flp^;Slc17a6^Flp^;Oprm1^fl/fl^* (n=7 for each cohort) (Fig. 1e). Immunohistochemistry for HA and preBötC specific markers showed the anatomical specificity of the viral injections (Fig. 1e) and RNAscope for *Oprm1*, *Slc32a1*, and *Slc17a6* mRNA combined with HA immunohistochemistry showed robust and specific *Oprm1* deletion (Fig. 1f, Extended data 1a).

We measured OIRD by assaying breathing via whole-body plethysmography in both normoxic or hypercapnic air after systemic injection of a single bolus of morphine (20mg/kg). We measured OIRD before and several weeks following AAV-Fon-Cre injection and *Oprm1* deletion (pre vs. post). Sham negative control mice showed no difference in pre versus post OIRD measurements and the *Slc32a1^Flp^*;*Slc17a6^Flp^*;*Oprm1^fl/fl^* group had the most robust rescue effect post OIRD, breathing rate and peak inspiratory airflow (PIF) that was 100% and 27% greater than pre-injection when assayed in normoxia (Fig. 1g, i-l, Extended data 1f). In comparison, the *Slc17a6^Flp^; Oprm1^fl/fl^* cohort showed a partial rescue in OIRD breathing rate when compared to the double-Flp group (33% vs. 100%) and a similar rescue in PIF (22% vs. 27%) (Fig. 1j-l, Extended data 1f). Likewise, the *Slc32a1^Flp^;Oprm1^fl/fl^* cohort showed a partial rescue in the OIRD breathing rate (54% vs. 100%) but no change in PIF (0%) (Fig. 1j-l, Extended data 1f). Importantly, baseline breathing was not changed in any cohort following viral injection (*Oprm1* deletion) and similar OIRD results were observed when assayed with hypercapnic air when breathing is stimulated and regularized (Extended data 1b-e, g). In summary, deleting *Oprm1* from either cell type produced a partial rescue of OIRD, indicating that opioid action on both MOR*^+^* excitatory and inhibitory preBötC neurons contributes to respiratory depression, with neither population accounting for it alone. A contribution from the excitatory neurons was expected^22^, but the comparable importance of the inhibitory neurons was not, and it raised the possibility that these cells play a broader role in breathing rhythm generation than previously appreciated.

### MOR^+^Vgat^+^ preBötC neurons are required for subconscious breathing and viability

We reasoned that if MOR^+^Vgat^+^ preBötC neurons were important for generating the breathing rhythm, then acutely silencing or ablating these neurons would disrupt breathing.

To acutely inhibit MOR^+^Vgat^+^ preBötC neurons, we constructed an AAV using the INTRSECT logic^25^ that expressed the soma targeted light-gated chloride channel fused to YFP, stGtACR2-YFP, after both Cre- and Flp-mediated recombination (AAV-ConFon-stGtACR2::YFP) (Extended data 2a-c). This AAV was injected into the preBötCs of *Oprm1^Cre^;Slc32a1^Flp^* mutant mice and immunohistochemical analysis of YFP demonstrated the specificity of preBötC targeting (Extended data 3a-b) and RNAscope for *Oprm1* and *Slc32a1* combined with YFP immunohistochemistry showed the restricted expression to MOR^+^Vgat^+^ neurons (Fig. 2a). Breathing was measured by whole-body plethysmography and bilateral optic fibers were implanted just dorsal to the preBötC to enable ectopic light-controlled inhibition the MOR^+^Vgat^+^ neurons (Extended data 3a-b). A several-second illumination severely impacted breathing: two animals ranging from shallower breaths with irregular rhythms to the cessation of breathing and in three animals a rapid onset and persistent pause in breathing (Fig. 2b-c, Extended data 4). To ensure that the inhibition of breathing was not secondary to a behavioral state change, we conducted the same optogenetic manipulation while the mouse was isoflurane-anesthetized and observed the same depression and cessation in breathing (Fig. 2c, Extended data 4). Light-responsive changes in breathing never occurred when virus failed to express and / or the fiber implant was misplaced (n=8, blinded controls, Extended data 3c-d) and when *Oprm1^Cre^* only animals were injected with the ConFon-stGtACR2::YFP virus (n=2), demonstrating that MOR^+^Vgat^+^ preBötC neurons are necessary for ongoing breathing to occur (Fig. 2c, Extended data 4). As an additional means to validate this novel result, we repeated these experiments with a distinct optogenetic actuator to silence neuronal activity, the anion conducting channel iC++ (AAV-ConFon-iC++), and found that inhibition of the MOR^+^Vgat^+^ preBötC neurons via this channel also stopped breathing (n=2) (included in Fig. 2c).

**Figure 2.**
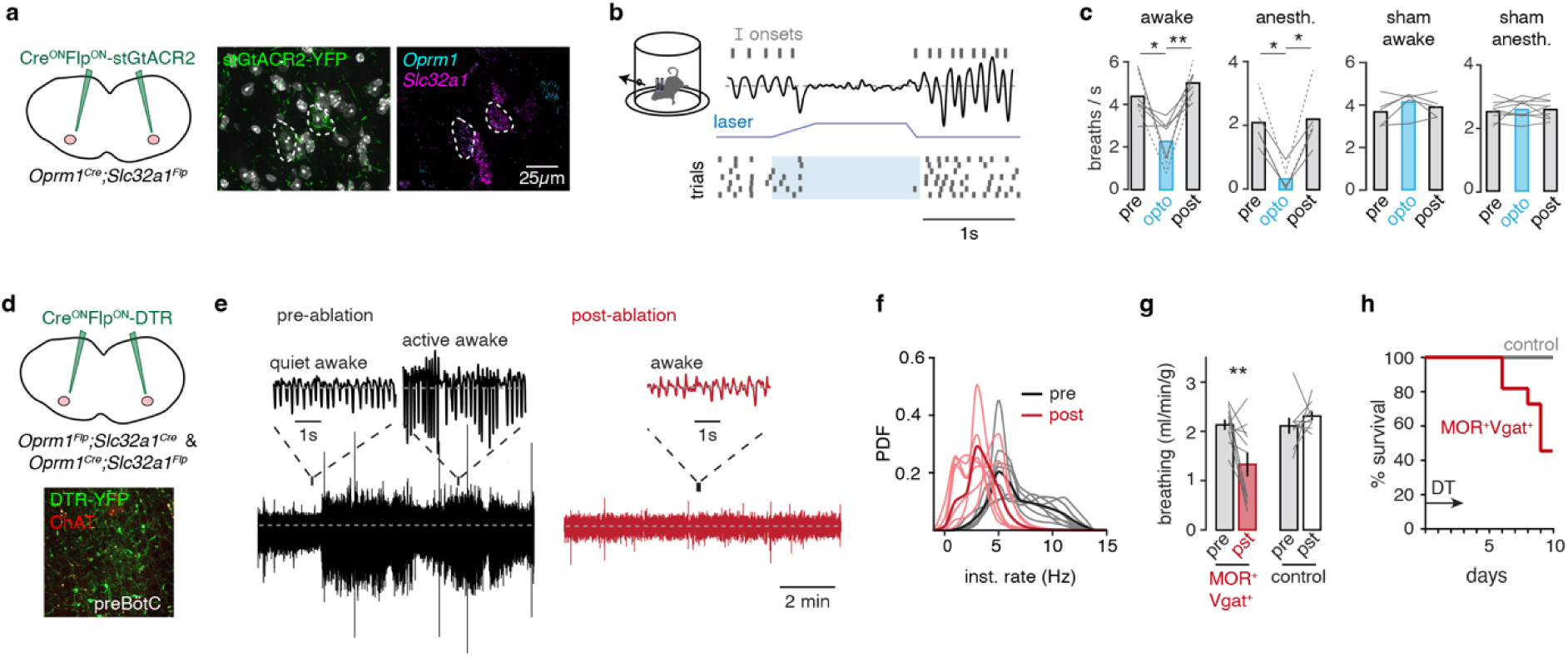
MOR^+^Vgat^+^ preBötC neurons are necessary for breathing and viability. **a.** Schematic of optogenetic inhibition of MOR^+^Vgat^+^ preBötC neurons bilaterally. *Oprm1^Flp^;Slc32a1^Cre^* mice injected with AAV Cre^ON^Flp^ON^-stGtACR2::YFP. RNAscope for *Oprm1* and *Slc32a1* and YFP immunostain in an injected mouse showing colocalization. **b.** Example breathing during a MOR^+^Vgat^+^ inhibition trial. Tick mark, inspiration onset. Raster of inspiration onset for seven trials. **c.** Quantification of average breath rate 10sec before, during, and after inhibition trials when awake or under isoflurane anesthesia. Each line represents an individual animal. Note, two animals were *Oprm1^Cre^;Slc32a1^Flp^* injected with AAV Cre^ON^Flp^ON^-iC++::YFP to validate the inhibition of breathing was not restricted to stGtACR2 (dashed lines). Friedman test; anesthetized experimental: *P* = 0.0239, n=5 (post-hoc: pre vs. during *q*=0.263, during vs. post *q*=0.012); awake experimental: *P* = 0.0023, n=7 (post-hoc: pre vs. during *q* = 0.0341, during vs. post *q* = 0.0044); awake control: *P* = 0.387, n=5; anesthetized control: *P*=0.625, n=9. Post-hoc comparisons by two-stage linear step-up FDR correction (Benjamini, Krieger and Yekutieli, Q = 0.05). \**q* < 0.05, \*\**q* < 0.01, n = number of animals. **d.** Schematic of neural ablation of MOR^+^Vgat^+^ preBötC neurons bilaterally. *Oprm1^Flp^;Slc32a1^Cre^* and *Oprm1^Cre^;Slc32a1^Flp^* mice injected with AAV Cre^ON^Flp^ON^-DTR::YFP. YFP immunostain in the preBötC prior to ablation. ChAT, Choline Acetyl Transferase. **e.** Example breathing plethysmography recordings before and after MOR^+^Vgat^+^ preBötC neuron ablation. PDF from each animal and average (bold). **f.** Probability density function (PDF) of instantaneous breath rate (Hz) before and after MOR^+^Vgat^+^ ablation. **g.** Minute ventilation in MOR^+^Vgat^+^ and control cohorts (N=11 and 9). Two-way repeated measures ANOVA; significant group × DT treatment interaction: F(1,18) = 7.916, \**P* = 0.0115; Post-hoc Šídák’s test: MOR^+^Vgat^+^ pre vs. post DT, adjusted \*\**P* = 0.0067; control pre vs. post DT, adjusted *P* = 0.717. **h.** Kaplan Meier survival curve after diphtheria toxin injection.

To determine if the essential role of the MOR^+^Vgat^+^ neurons for breathing identified by acute inhibition can ultimately be compensated for, we generated an INTRSECT AAV with the ConFon expression of the diphtheria toxin receptor fused to YFP (DTR-YFP), whereby subsequent systemic delivery of diphtheria toxin (DT) will selectively ablate DTR expressing cells. This AAV was injected into the preBötCs of *Oprm1^Flp^;Slc32a1^Cre^* and *Oprm^Cre^;Slc32a1^Flp^* mutant mice and YFP expression confirmed robust and specific DTR expression within the preBötC (Fig. 2d). Note, the *Oprm1^Flp^* and *Oprm1^Cre^* lines mark the same neurons and can be used interchangeably (Extended data 2d). Breathing was measured by whole-body plethysmography and animals were divided into DT or control cohorts (n=11 vs. 9) and injected for three days. Thereafter, breathing was measured for, up to three weeks depending on viability. In all DT-injected mice, breathing became abnormal with characteristics such as irregularity to very shallow but rapid breathing (Fig. 2e-f). Overall, breathing was decreased in frequency and peak inspirator airflow (PIF), resulting in a reduced cumulative volume of air inspired over time (minute-ventilation) (Fig. 2g, Extended data 5). These different, but atypical, breathing patterns likely reflect the complexity of the physiological adaptations to a dysfunctional breathing rhythm. Most dramatically, ∼60% of the DT injected cohort died within one week demonstrating the necessity of the MOR^+^Vgat^+^ preBötC neurons for a life-sustaining breathing rhythm (Fig. 2h). Importantly, breathing was unchanged in the control group composed of *Slc32a1^Cre^* mice injected with the AAV ConFon-DTR and DT (n=5) and *Slc32a1^Cre^; ROSA-LSL-Sun1::eGFP* and DT (n=4) and no mortality was observed (Fig. 2e-h).

### The activity of MOR^+^Vgat^+^ preBötC neurons is locked to the inspiration phase of the breath

Since MOR^+^Vgat^+^ neurons are anatomically localized within the preBötC and are necessary for breathing, we anticipated that for them to be central to forming the breathing rhythm, they should have activity that is locked to a specific phase of the breath. We assessed this by ‘optotagging’^26^ which allows us to monitor neural spiking activity of genetically labeled cell types. We injected an AAV containing the ConFon light gated cation channel, Channel rhodopsin fused to YFP (ChR2-YFP) into the preBötC of *Oprm1^Flp^;Slc32a1^Cre^* mutant mice and then, under anesthesia, we exposed the preBötC to brief flashes of light while simultaneously recording extracellular neural activity from a two-shank 64 channel probe. A single-unit was considered tagged if the first spike occurred within ten milliseconds of light onset with low jitter (Fig. 3b, Extended data 6), the spike waveform was preserved (Fig. 3b), and light-induced spikes reliably occurred during stimulation at all trials (Fig. 3b-c). Prior to the optotagging protocol, we recorded the neural activity and breathing as a baseline period so that we could then determine the endogenous breathing related spiking activity of the optotagged units. The relationship between spiking and breathing was determined by transforming breaths into polar coordinates and plotting a histogram of the spike rate (Fig. 3d-e). The mean vector of this histogram defined the peak breath phase that the unit was active (Fig. 3e). Importantly, we validated that ChR2-YFP was selectively expressed in MOR^+^Vgat^+^ neurons by RNAscope (Fig. 3a) and, thus, any light responsive unit is MOR^+^Vgat^+^.

**Figure 3.**
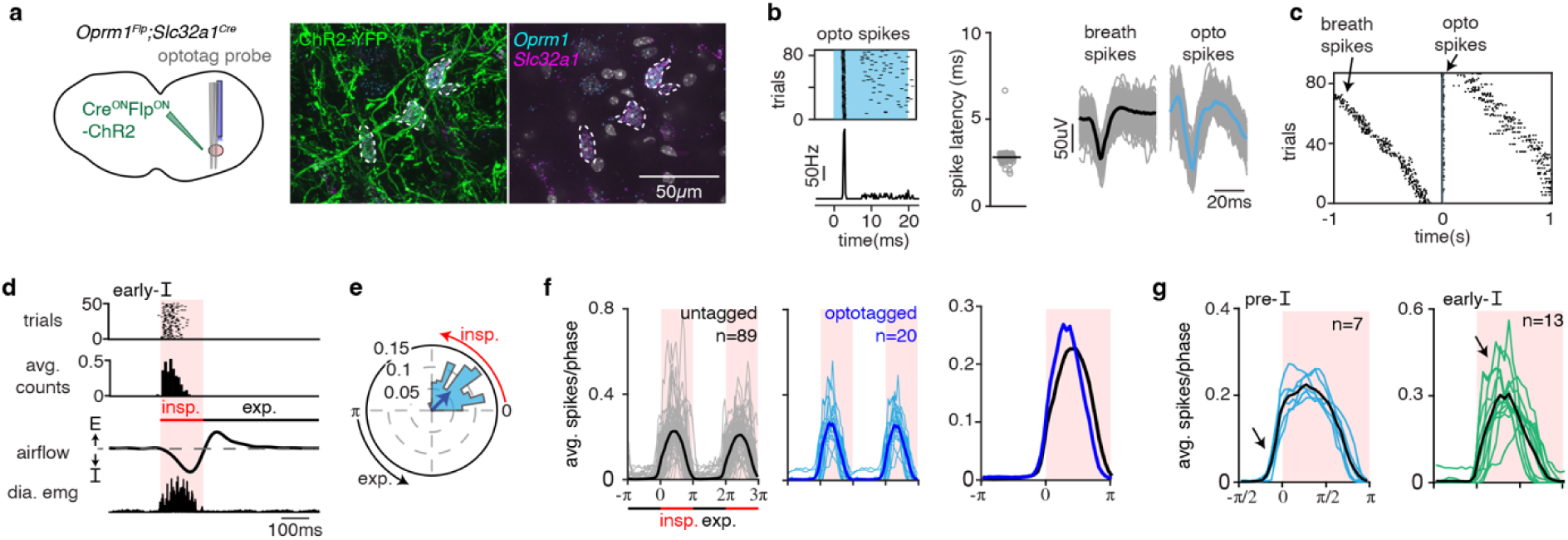
Optotagging reveals that MOR^+^Vgat^+^ preBötC neurons are active during the early part of inspiration. **a.** Schematic of optotagging of MOR^+^Vgat^+^ preBötC neurons. *Oprm1^Flp^;Slc32a1^Cre^* mice injected with AAV Cre^ON^Flp^ON^-ChR2::YFP and multiunit electrode with light fiber inserted into preBötC. RNAscope for *Oprm1* and *Slc32a1* and YFP immunostain in an injected mouse showing colocalization. **b.** Raster and histogram of spikes following a 20ms light pulse in a single unit. Right, latency to first spike for each trial and waveform for endogenous spikes (breath spikes) and opto induced spikes for this unit. **c.** Spiking pattern for a single unit during ongoing breathing before and after the 20ms light pulse. Note, light evokes spikes occur at all phases of the breath. **d.** Example endogenous spike pattern for an optotagged unit during anesthetized breathing. This unit spikes at the beginning of inspiration defined by both airflow and diaphragm muscle EMG activity. **e.** Histogram of phase that each spike in **d.** occurs displayed as a polar plot. **f.** Probability density function (pdf) of spiking phase for each unit during two sequential breaths. Black, untagged preBötC units. Blue, tagged preBötC units. Bold line, average. **g.** PDFs of optotagged units separated by those with onset preceding inspiration (pre-I, n=7) and those at inspiration onset (green, n=13). Back line, average.

Across nine experiments, we collected 143 single units within the preBötC with respiratory phase-locked activity. Recording sites were verified by coating the electrode with dye to confirm targeting. Of these units, 76% (109/143) were inspiratory, 22% (31/143) were expiratory, and 2% (3/143) fired precisely at the inspiratory-to-expiratory transition (transitional) (Fig. 3, Extended data 6). Optogenetic tagging identified 25 units as MOR^+^Vgat^+^ - 18% of inspiratory units (20/109), 10% of expiratory units (3/31), and two of the three transitional units (Fig. 3, Extended data 6). The phase distribution of tagged MOR^+^Vgat^+^ units (80% inspiratory, 12% expiratory, 8% transitional) broadly mirrored that of the preBötC population as a whole.

We next classified inspiratory units as pre-inspiratory (pre-I) or inspiratory (Insp). Tagged MOR⁺Vgat⁺ units were comprised of a mixture of both subtypes, in proportions comparable to untagged inspiratory units (Fig. 3f-g). Together, these findings indicate that MOR⁺Vgat⁺ neurons constitute a small inhibitory population that is active during inspiration and distributed across pre-I and Insp subtypes much like the excitatory inspiratory preBötC population. This raised the question of what an inhibitory output timed to inspiration contributes to the rhythm.

### Viral circuit mapping provides a scaffold for reciprocal inhibition between inspiratory and expiratory neurons

The simplest explanation for how silencing inspiratory MOR⁺Vgat⁺ neurons stops breathing is disinhibition: if these neurons phasically inhibit a distinct inhibitory population during inspiration, then removing them would release that population, allowing it to continuously suppress inspiration and halt breathing. This model predicts that the downstream population is itself inhibitory and fires during expiration. The Bötzinger Complex (BötC), immediately adjacent to the preBötC, has precisely these properties as it is composed almost entirely of inhibitory neurons with expiratory phase-locked activity^4,8,27–30^. We therefore mapped whether the MOR⁺Vgat⁺ neurons projected into the BötC. We anterogradely traced the morphology of the MOR^+^Vgat^+^ neurons by unilaterally injecting the AAV-ConFon-eYFP into the preBötC of *Oprm1^Cre^;Slc32a1^Flp^* mutant mice (Fig. 4a). Serial sectioning of the brain and immunostaining for YFP revealed that the MOR^+^Vgat^+^ neurons had dense axonal projections that extended rostrally to the ipsilateral BötC anatomical region and more sparse projections in the contralateral BötC (Fig. 4b). This anatomical study provides a substrate by which the inspiratory MOR^+^Vgat^+^ preBötC neurons can directly suppress the nearby expiratory neurons.

**Figure 4.**
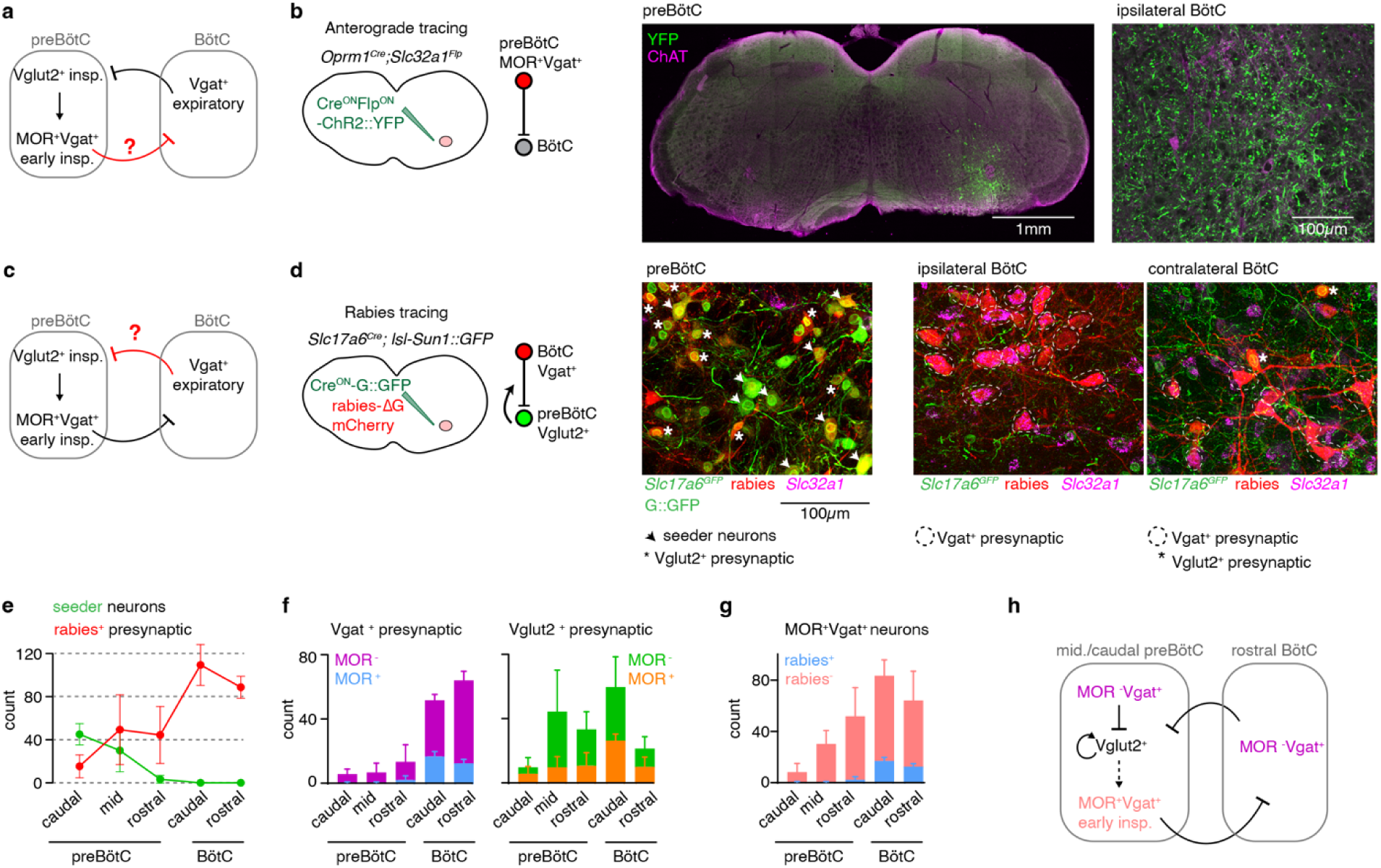
Anterograde and retrograde tracing identifies a scaffold for MOR^+^Vgat^+^ preBötC neuron reciprocal inhibition. **a.** Hypothesis of anterograde tracing. MOR^+^Vgat^+^ preBötC neurons are predicted to inhibit the inhibitory neurons with expiratory activity in the BötC. **b.** Anterograde tracing method. Unilateral injection of Cre^ON^Flp^ON^-ChR2::YFP in *Oprm1^Cre^;Slc32a1^Flp^* mice. Coronal section of the medullary brainstem containing the YFP somas localized to the preBötC. Right, magnification of the ipsilateral BötC showing dense YFP axons. ChAT, Choline Acetyl Transferase. **c.** Hypothesis of retrograde tracing. MOR^-^Vgat^+^ BötC neurons are predicted to inhibit the Vglut2^+^ preBötC neurons. **d.** Rabies tracing method. Unilateral preBötC injection of Cre^ON^-Glycoprotein::GFP-TVA in *Slc17a6^Cre^*;*ROSA-LSL-Sun1::eGFP* mice. After four weeks the G-deleted EnvA rabies-mCherry is injected into the preBötC. Seeder cells for tracing are cytoplasmic GFP^+^mCherry^+^ and presynaptic neurons are only mCherry^+^. Example images from the injected preBötC and ipsi and contralateral BötC with immunostaining for YFP and mCherry and RNAscope for *Slc32a1*. Arrow, seeder cells are only found in the preBötC. Asterisk, mCherry^+^ Vglut2^+^ presynaptic preBötC neuron (Sun1-GFP expressing). Dashed circle, mCherry^+^ Vgat^+^ presynaptic BötC neuron. **e.** Quantification of preBötC Vglut2^+^ seeder and presynaptic neurons throughout the preBötC and BötC (N=3 tracing studies). **f.** Quantification of Vgat^+^ or Vglut2^+^ preBötC and BötC neurons that are MOR^+^ and MOR ^-^ by RNAscope and presynaptic to the preBötC Vglut2^+^ neurons. **g.** Quantification of MOR^+^Vgat^+^ neurons that are presynaptic to preBötC Vglut2^+^ neurons. **h.** Summary schematic of anatomical and molecular tracing data.

If the MOR^+^Vgat^+^ neurons provide a phasic inhibitory signal to BötC expiratory neurons, then we also predict that there should be anatomical evidence for expiratory neurons to suppress the excitatory preBötC neurons that generate inspiration. We designed a tracing experiment to test two predictions: (1) that inhibitory (Vgat⁺) neurons in the BötC region are presynaptic to excitatory (Vglut2⁺) neurons in the preBötC, and (2) that MOR⁺Vgat⁺ neurons are not among them (Fig. 4c). We used the monosynaptic rabies virus, a genetic marker to label Vglut2⁺ neurons, and RNAscope for *Slc32a1* and *Oprm1* to determine the molecular identity of neurons presynaptic to excitatory preBötC neurons. The preBötC of *Slc17a6^Cre^; ROSA-lsl-Sun1::eGFP* mice was injected with AAV-DIO-Glycoprotein-EnvA-GFP (G-GFP) and then, after several weeks, with the G deleted TVA coated rabies virus expressing mCherry. Thus, unilateral preBötC neurons where the synaptic tracing originates (seeder cells) express somatic GFP (G-GFP), inner nuclear membrane GFP (Sun1-GFP), and mCherry and the presynaptic neurons are either mCherry^+^Vgat^+^(inhibitory presynaptic) or mCherry^+^Sun1-GFP^+^ (excitatory presynaptic) (Fig. 4d-e, Extended data 7a). Additional cell typing was done for *Oprm1* (RNAscope) and quantifications spanned the rostral and caudal BötC and rostral, middle, and caudal preBötC regions (Extended data 7).

Overall, about two-thirds of the presynaptic neurons were localized to the BötC versus the preBötC (61±8% vs. 39±8%), and within the BötC, 59±3% were Vgat^+^, demonstrating a strong synaptic input from the BötC to the excitatory neurons within the preBötC (Fig. 4f, Extended data 7). Within the preBötC, most presynaptic neurons were Vglut2^+^ (81±2%), consistent with previously reported strong recurrent excitation among preBötC neurons (Fig. 4e-f, Extended data 7). Interestingly, a third (32±6%) of the excitatory presynaptic neurons within the preBötC expressed *Oprm1*, and, importantly, very few of the presynaptic inhibitory neurons expressed *Oprm1* (8±6%) despite being present in the preBötC (Fig. 4f-g, Extended data 7). In summary, the local circuit mapping demonstrates that the majority of the inhibitory input to excitatory preBötC neurons comes from the BötC (83±7%), and very little from preBötC MOR^+^Vgat^+^ neurons, providing a scaffold for reciprocal inhibition between expiratory inhibitory neurons (Fig. 4h). Furthermore, the apparent participation of MOR^+^Vglut2^+^ neurons in a recurrent excitation demonstrates how they likely slow breathing during OIRD.

### Optogenetic inhibition of MOR^+^Vgat^+^ neurons de-represses expiratory neurons during inspiration leading to failed breaths

To test whether MOR⁺Vgat⁺ neurons enable the expiratory-to-inspiratory phase transition by repressing local expiratory neurons, we optogenetically inhibited these cells using stGtACR2 while simultaneously recording single-unit activity from the BötC and preBötC, breathing airflow, and diaphragm electromyography signals (EMG) in isoflurane-anesthetized mice (Extended data 8).

When MOR⁺Vgat⁺ neurons were continuously inhibited, breathing progressively deteriorated. Breaths became weak, with reduced diaphragm EMG amplitude, and periods of absent or irregular breathing lasting up to several seconds appeared (Fig. 5b). These results phenocopy our earlier bilateral optogenetic inhibition experiments (Fig. 3). Abnormal breaths were interspersed with normal breaths rather than occurring continuously throughout the trial, which we call “failed breaths”. To define failures without prior assumptions, we performed principal components analysis on all breaths from these experiments, with and without laser. Variance was captured by two features: expiratory duration (PC1) and peak inspiratory airflow (PIF, PC2) (Fig. 5c). We used each of these PCs to define failed breaths independently, applying the same thresholding criterion of either a two or three standard deviation from the baseline mean - breaths with PIF below and breaths with expiratory duration above (Fig. 5b, d). The two criteria did not reliably identify the same breaths since prolonged expirations did not accompany every low-PIF breath and nearly all inhibition trials contained failed breaths (81.4 ± 18.6%, mean ± SD, n=7 experiments, 6 animals). Importantly, the longest expiratory intervals in these experiments occurred exclusively during the periods of optoinhibition (Fig. 5b).

**Figure 5.**
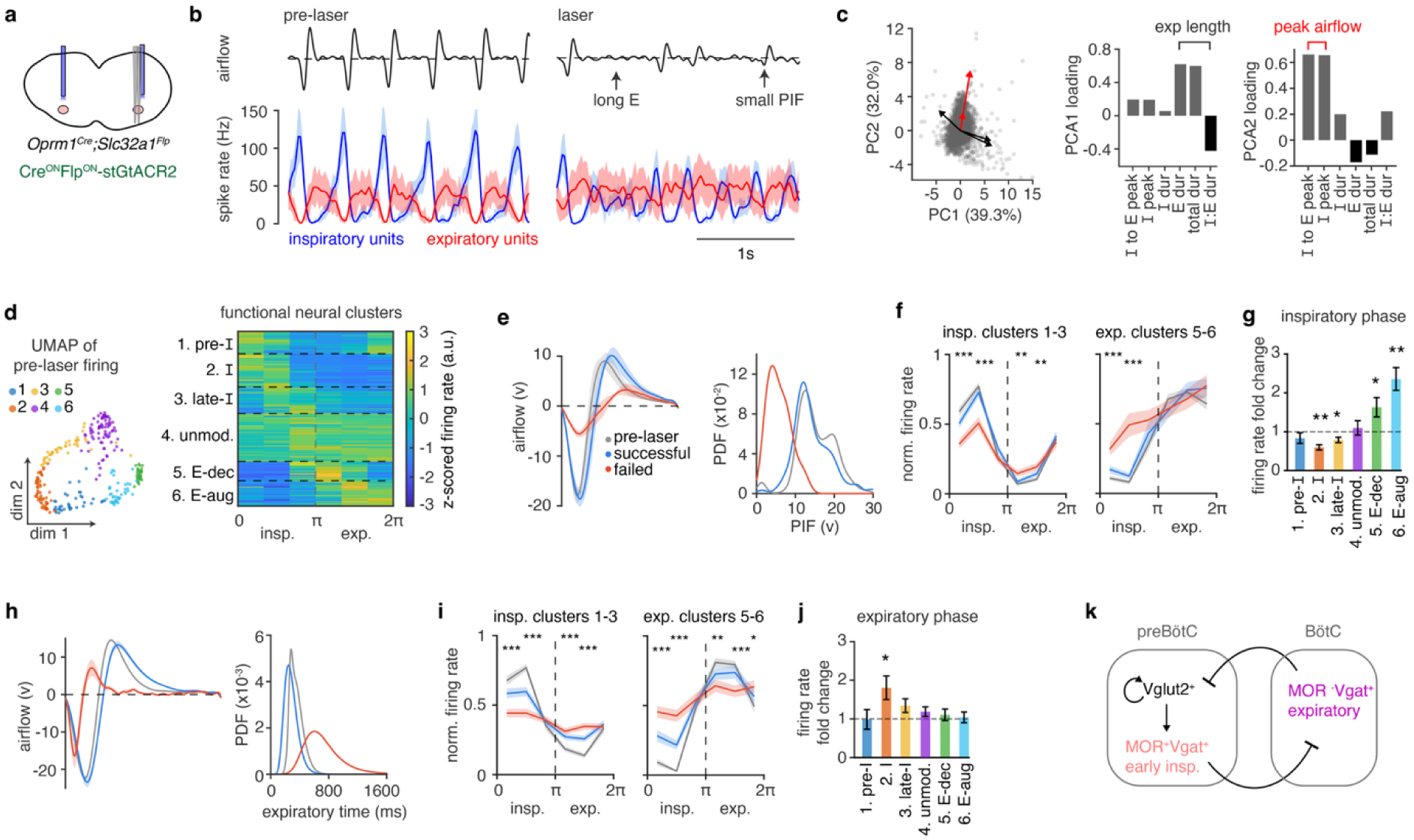
Optogenetic inhibition of MOR^+^Vgat^+^ preBötC neurons causes expiratory neurons to be active during inspiration when breathing fails. **a.** Schematic of optogenetic inhibition of MOR^+^Vgat^+^ preBötC neurons in anesthetized mice while conducting multi-unit electrophysiology of expiratory and inspiratory neurons. *Oprm1^Cre^;Slc32a1^Flp^* mice injected with AAV Cre^ON^Flp^ON^-stGtACR2::YFP and multiunit electrode with light fiber inserted into preBötC. b. Example of breathing airflow and smoothed population firing rate (Hz) for inspiratory (n=8) and expiratory units (n=7) before and during the laser period. c. PCA of six per-breath metrics (n = 3,284 breaths; pre-light and during light). Scatter plot of all breaths in PC1–PC2 space; arrows indicate loading directions. PC1 is driven by expiratory duration; PC2 by peak inspiratory airflow. Bar plot shows loadings for all six metrics. d. UMAP and heat map of phase-resolved firing rate of all recorded units (z-scored per unit), grouped into six clusters by hierarchical clustering: pre-inspiratory (1. pre-I), inspiratory (2. I), late-inspiratory (3. late-I), not modulated by breathing (4. unmod.), expiratory decrementing (5. E-dec), and expiratory augmenting (6. E-aug). e. Mean airflow waveform for pre-laser, successful, and failed (defined by PIF) breaths, time-normalized to a unit interval (0 to 1) for averaging. Right, probability density function (PDF) of PIF (v, voltage) for all three breath types. f. Phase-resolved firing rate profiles during the breath binned into six phases for the inspiratory (clusters 1-3) and expiratory clusters (clusters 5-6) for all three breath types. Significance markers indicate pre-laser vs. failed comparisons. \**q* < 0.05, \*\**q* < 0.01, \*\*\**q* < 0.001; paired t-tests, Benjamini-Hochberg FDR correction, n = 136 (inspiratory) and 74 (expiratory) units across 7 experiments. **g.** Change in firing rate during the inspiratory phase, comparing pre-laser to failed breaths (fold-change). *P* values from one-sample t-tests (null: fold-change = 1; *P* < 0.05) **h-i.** As in **e**-**f**, for the failed breaths defined by expiratory duration. **j.** As in **g**., change in firing rate during the expiratory phase comparing pre-laser to failed breaths defined by PC1. **k.** Summary schematic of reciprocal inhibition between the preBötC inspiratory and BötC expiratory neurons mediated by the MOR^+^Vgat^+^ preBötC neurons.

Raw neural data were processed through Kilosort 4, manually curated in Phy, and filtered using quality control metrics (see Methods), yielding 289 isolated single units across seven experiments (Extended data 8). Phase-resolved firing rate profiles across six bins spanning the respiratory cycle (0 to 2π) were computed for each unit and submitted to hierarchical clustering, identifying six functional subtypes (silhouette = 0.487): three inspiratory clusters (Cluster 1, pre-inspiratory ramp, n=35; Cluster 2, peak at inspiration, n=45; Cluster 3, late inspiratory, n=39), two expiratory clusters (Clusters 5, decrements during expiration, n=24; Cluster 6, augments during expiration, n=28), and one non-respiratory cluster (Cluster 4, n=75) (Fig. 5d). UMAP visualization confirmed that the five respiratory clusters arranged continuously along a circular manifold reflecting the respiratory cycle, while the non-respiratory cluster formed a discrete off-axis population (Fig. 5d).

We next examined how the firing rate profile of each cluster changed during failed breaths, first defined by peak inspiratory airflow (PIF) (Fig. 5e). Inspiratory clusters (clusters 1-3) showed graded suppression during failed breaths (fold change: Cluster 1: 0.57, Cluster 2: 0.90, Cluster 3: 0.75), with phase-bin analysis confirming significant suppression during inspiration in Cluster 2 (4/6 bins, FDR-corrected p<0.05) and at the early inspiratory phase in Cluster 1 (1/6 bins, p<0.05) (Fig. 5f-g, Extended data 9-10a). Both expiratory clusters (Clusters 5 and 6) showed elevated firing during failed breaths, with significant invasion of the inspiratory phase by Cluster 5 (fold change: 1.54; 3/6 bins, p<0.05) (Fig. 5f-g, Extended data 9-10a). The non-respiratory Cluster 4 showed no modulation (fold change: 1.17, p>0.38), confirming specificity to respiratory-circuit neurons (Extended data 9).

We also examined the firing profile for each cluster during failed breaths defined by a prolonged expiratory duration (Fig. 5h). Because one experiment contained no prolonged expiratory breaths, this analysis was restricted to six experiments, reducing the total units analyzed (n=246 single units). Inspiratory clusters again showed suppressed firing while expiratory clusters were elevated during the inspiratory phase (Fig. 5i-j, Extended data 9 and 10b). During periods of prolonged expiration, the expiratory clusters did not show a significant increase in activity (Fig. 5j), instead they exhibited a tonic, sustained activity pattern. (Fig. 5i). Interestingly, Cluster 2 showed elevated firing during the prolonged expiratory phase (Fig. 5i, fold change: 1.80 ± 0.31, p=0.046), consistent with a model whereby a synchronization to produce the burst of activity to drive inspiration cannot be achieved, resulting in the prolonged expiratory pause.

Together, these two breath failure types – small or prolonged - reveal complementary aspects of the same preBötC / BötC network dysfunction: suppression of inspiratory drive and invasion of the inspiratory phase by expiratory units cause a small breath, and when this suppression by expiratory units persists enough, the inspiratory units fail to trigger a breath, causing a prolonged expiratory period. These findings support a model in which MOR⁺Vgat⁺ neurons enable the expiratory-to-inspiratory phase transition by suppressing expiratory activity, and their silencing locks the network in an expiratory-dominant state.

## Discussion

By targeting our study of the preBötC and breathing to the µ-opioid receptor expressing neurons within, we uncovered an unexpected and essential function of a subset of inhibitory neurons (MOR^+^Vgat^+^). We used novel intersectional genetic and viral approaches and found that ablation of these neurons is lethal and acute silencing abolishes breathing, demonstrating their irreplaceable role in establishing a breathing rhythm. MOR^+^Vgat^+^ neurons are predominantly active during the inspiratory breath phase and are required both for the initiation and execution of inspiration. Perturbation of MOR^+^Vgat^+^ neural activity *in vivo* produces stereotyped failures in breathing: expiratory activity ectopically invades the inspiratory phase coincident with suppressed inspiratory neuron firing, resulting in a failure to execute a breath, and, separately, prolonged expiratory periods are characterized by tonic and asynchronous activity in both expiratory and inspiratory neuron populations, culminating in a failure to initiate a breath. These findings, when combined with the synaptic connectivity revealed by our rabies virus tracing experiments, support a model in which the MOR^+^Vgat^+^ inspiratory neurons suppress the inhibition from expiratory neurons to ensure a smooth and complete transition from expiration to inspiration.

A long-standing debate since the discovery of the preBötC has been over the identity of a core rhythm-generating circuit^3,5,8,14,31^. Currently, the central question is whether the breathing rhythm emerges as a property of interconnected preBötC excitatory neurons alone, or whether the excitatory neurons embedded within an inhibitory network constitute the functional rhythm-generating unit. The former view holds that the balance between background excitation and inhibition upon preBötC excitatory neurons governs the emergence and frequency of synchronous inspiratory bursts, but this view also leaves open the question of what actively shifts that balance when inhibitory tone is ongoing, like during the expiration phase of the breath. We propose that MOR^+^Vgat^+^ neurons serve precisely this function, by suppressing expiratory inhibitory drive at the appropriate phase of the breath cycle, they tip the excitation-inhibition balance in favor of the preBötC excitatory network, enabling the emergence of a synchronous inspiratory burst and breath onset. These findings expand the boundaries of the core rhythm-generating circuit beyond excitatory neurons to include inhibitory cell types and implicate the neighboring BötC expiratory neurons as an integral node in this extended network. Our neural recordings and anatomy are consistent with reciprocal inhibition between MOR^+^Vgat^+^ neurons and BötC expiratory neurons, yet direct synaptic connectivity remains to be established and will require molecular tools for selective genetic access to the BötC cell types. If confirmed, such reciprocal inhibition would constitute a core breathing circuit that is a half-center oscillator with an embedded excitatory network, conferring robust phase switching and precise timing of the expiratory to inspiratory transition that an excitatory circuit alone cannot provide^8^. Recently it has been shown that opioids suppress breathing by slowing the population dynamics rather than a loss of the rhythmic structure^32^, and our data consistently demonstrates that both the excitatory and inhibitory components of the structure contribute to opioid respiratory depression.

It is truly remarkable that our ability to live and breathe depends upon the dozens of MOR^+^Vgat^+^ neurons. Circling back in time to the 1980s, classical *in vivo* electrophysiology studies provided indirect evidence for reciprocal inhibitory interactions in the mammalian brainstem respiratory system^29,33^, making reciprocal inhibition one of the earliest proposed mechanisms for rhythm generation^34^. However, this model remained untested since a cellular identity of the neurons involved remained unknown preventing the selective manipulation of this connectivity. With the advent of modern genetic and viral tools, coupled with our study of opioids, we were able to take cell-type specific approaches to resolve this long-standing question. With this circuit now defined, a new set of questions comes into focus: can the expiratory neurons in the BötC be molecularly defined^30^? How do chemical and lung sensory feedback signals integrate into the network to alter the pace of breathing^35^? How is the rhythm modulated by endogenous neuropeptides and hormones, like enkephalin? How is the basic rhythm transformed into the complex phase-specific motor patterns that coordinate the tens of muscles used to breathe? And how does disruption of this circuit contribute to respiratory failure such as central sleep apnea and sudden infant death syndrome? The newly identified inhibitory components now provide multiple cellular entry points from which these questions can be addressed.

## Materials and Methods

### Animals

Mice were housed in a 12-hour light/dark cycle with unrestricted food and water. All animal experiments were performed in accordance with national and institutional guidelines with standard precautions to minimize animal stress and the number of animals used in each experiment. *Oprm1*^Cre::GFP^ (strain 035574), *Oprm1*^fl/fl^ (strain 030074), *Slc17a6*^Cre^ (strain 016963), *Slc17a6*^FlpO^ (strain 030212), *Slc32a1*^Cre^ (strain 028862), *Slc32a1*^FlpO^ (strain 031331), *ROSA-LSL-Sun1::eGFP* (strain 021039) were all purchased from Jackson Laboratory. The *Oprm1*^FlpO^ strain was generated and provided by the lab of Dr. Greg Scherrer (UNC at Chapel Hill). Genetically modified mice were selected regardless of sex as experimental or control for all behavioral and anatomical experiments.

### Recombinant viruses

The following viruses were purchased for use in this study: AAV-hSyn Con/Fon hChR2(H134R)-EYFP (Addgene 55645-AAV5), AAV-nEF-Con/Fon-iC++-EYFP (Addgene 137155-AAV8), AAV-hSyn Con/Fon EYFP (Addgene 55650-AAV8), AAV2-synP-FLEX-splitTVA-EGFP-B19G (Addgene 52473-AAV2), EnvA-SiR G-Deleted Rabies-FlpO-mCherry (Ciabatti et al., 2017; The Viral Vector Core at the Salk Institute for Biological Sciences).

### Fon-Cre::HA AAV2/5 construction and validation

The codon optimized version of Cre (iCre) fused with three 3’ HA tags was cloned in the inverted orientation between FRT-FRT5 and FRT-FRT5 cassettes with the Sal1 and Asc1 restriction enzymes. Expression of iCre::HA is driven by the CAG promoter, the transcript is stabilized by a WPRE, and transcription is terminated by a hGH poly(a) signal. The viral titer is 7.98 x 10^12^ / mL. Validation was performed by RNAscope and HA immunohistochemistry (Extended Data 1).

### ConFon-stGTACR2::YFP AAV2/5 construction and validation

Cre and Flp inducible stGTACR2::YFP was cloned via the INTRSECT logic from the ConFon-iC++ AAV backbone (Addgene plasmid #137155). The fusion protein was separated into three fragments that were cloned as shown in Extended Data 2. Frament 1 (5’ stGTACR2) was cloned with Sac1 and Nhe1. Fragment 2 (3’ stGTACR2 and 5’ YFP) was cloned with Spe1 and Not1. Frament 3 (3’ YFP) was cloned with Sal1 and Asc1. The viral titer is 1 x 10^13^ / mL. Validation was performed by transfection of Cre, Flp, or Cre + Flp plasmids with ConFon-stGTACR2::YFP plasmid in HEK cells (Extended Data 2). YFP expression was quantified to determine Cre and Flp dependence.

For electrophysiological recordings, HEK293T cells (ATCC) were grown in DMEM, 10% fetal calf serum, and 1% penicillin/streptomycin at 37°C, 5% CO2. 1 µg of pnEF-ConFon-stGTACR2::YFP, 100 ng of pCAG-Cre (Cre), and 100 ng of pAAV-EF1a-mCherry-IRES-Flpo (Flp) were co-transfected to HEK293T cells using Lipofectamine 3000 (Thermo Fisher Scientific) according to manufacturer’s protocol in 6-well plates. The following day, transfected cells were dissociated and plated onto coverslips coated with Cell-Tak (Corning) for recording to validate an inward chloride current (Extended Data 2). Whole-cell patch clamp recordings were done with an Axopatch 200B amplifier (Molecular Devices) connected to Digidata 1550B (Molecular Devices), which was connected to pClamp software (v.10.7), sampling at 10 kHz and filtering at 1 kHz. The membrane potential was not corrected for liquid junction potentials and was held at 0 mV throughout the recording. Patch electrodes (3–6 MΩ) were pulled from borosilicate capillaries (BF-150-110-10, Sutter Instrument). The external solution contains 140 mM NaCl, 5 mM KCl, 2 mM CaCl_2_, 2 mM MgCl_2_, 10 mM d-glucose, and 10 mM HEPES-Na (pH 7.4). Intracellular solution consisted of 140 mM K-gluconate, 5 mM NaCl, 1 mM MgCl_2_, 10 mM EGTA-K, and 10 mM HEPES-K (pH 7.2). To validate cell-type specific expression of AAV-ConFon-stGTACR2::YFP *in vivo*, we injected the virus into *Oprm1*^Cre^;*Slc32a1*^FlpO^ mice and combined both RNAscope (*Oprm1* and *slc32a1*) and YFP immunohistochemistry on brainstem tissues (Fig. 2).

### ConFon-DTR::YFP AAV5 construction and validation

Cre and Flp inducible Diphtheria Toxin Receptor (DTR) constructed, validated, and provided by the lab of Dr. Lief Fenno (University of Texas at Austin). The viral titer is 1 x 10^13^ / mL.

### Stereotaxic viral injection and optic fiber implantation

Viral injections were delivered through borosilicate glass pipettes attached to a nanoject injection pump (Drummond Scientific). AAV vectors were targeted bilaterally to the preBötzinger complex (preBötC) using the following stereotaxic coordinates relative to bregma (length between bregma-lambda: 4.0mm): AP-6.6 mm, ML ±1.33 mm, DV-4.75 mm from the pial surface. A volume of 100nL was injected bilaterally per hemisphere for μ-opioid receptor (*MOR*) ablation, optogenetic, and *MOR*⁺*Vgat*⁺ cell ablation studies. For anterograde and rabies-mediated transsynaptic tracing studies, a smaller volume of 60nL was injected unilaterally into the preBötC. Animals were allowed a minimum incubation period of 4-5 weeks post-injection to achieve sufficient viral expression prior to any experimental manipulation. The G-deleted Rabies virus was then injected and allowed an incubation period of 9 days.

Optic fibers were implanted bilaterally, 2 weeks following viral injection at the same AP and ML coordinates, positioned 200μm dorsal to the injection site (DV-4.55 mm from pial surface) to allow light delivery immediately above the targeted cell population. Implants were secured to the skull using a two-component dental cement system consisting of Metabond as a base layer for strong adhesion followed by Orthojet for additional stability and structural support. Fiber optic cannulas (RWD Life Science, 200-μm core diameter, flat-polished tip) were used for all implants. For in vivo neural recordings, a cranial window was prepared unilaterally over the preBötC entry point, while an optic fiber was implanted on the contralateral side.

### Whole-Body Plethysmography for measurement of breathing in mice

Breathing was measured using whole-body unrestrained plethysmography chambers in awake mice. Inspiratory and expiratory onsets were defined by zero-crossings of the airflow signal. All respiratory parameters such as breathing frequency, peak inspiratory flow, tidal volume, and minute ventilation were derived from the plethysmography airflow signal with custom MATLAB codes. Depending on experimental protocols, breathing was measured at room temperature in 21% O_2_ balanced with N_2_ (normoxia) or 21% O_2_, 5% CO_2_ balanced with N_2_ (hypercapnia).

### Opioid-induced respiratory depression (OIRD)

Breathing traces were collected using EMKA iOX2 software at 1kHz sampling rate. Mice were habituated to the plethysmography chamber for 2–3 days before experiments. Breathing was recorded for 40 min following intraperitoneal injection of saline or morphine (20 mg/kg) under normocapnic conditions, followed by 10 min of hypercapnic challenge. This protocol was repeated twice for each condition to establish baseline responses. Mice then received intraperitoneal injections of an AAV encoding a Flp-dependent Cre recombinase for cell-type-specific MOR deletion; control mice received an AAV encoding GFP. Breathing was reassessed 4-5 weeks post-injection using the same saline/morphine protocol.

### PreBötC MOR^+^Vgat^+^ neurons ablation

Mice received AAV viral injections into the preBötC encoding the diphtheria toxin receptor (DTR) and were allowed to express for 4 weeks. Baseline breathing was recorded by whole body plethysmography in normocapnic conditions before diphtheria toxin (DT; 30 μg/kg, i.p.) was administered on three consecutive days to ablate the targeted population. Breathing was subsequently monitored for up to 3 weeks (dependent on animal viability) under normocapnic conditions.

### Acute bilateral MOR^+^Vgat^+^ optogenetic inhibition

Airflow was measured in normocapnic conditions via a differential pressure transducer (spirometer, AD Instruments) and recorded in LabChart (AD Instruments) at 1 kHz. Mice were habituated in the chamber for 15 min before each experiment. Light was delivered by a 473nm blue diode-pumped solid-state (DPSS) fiber-coupled laser system (maximum total power: 15 mW at fiber tip) via a split fiber-optic patch cable (200μm core, Doric Lenses) connected to bilateral implanted fiber-optic cannulas (200μm core). Ramped light pulses varied between 1, 5, and 10-sec durations. For experiments performed under anesthesia, mice were lightly anesthetized and maintained with isoflurane (0.8∼1.5%) and diaphragm EMG was recorded simultaneously using Teflon-coated silver hook electrodes implanted directly on the diaphragm, amplified (A-M Systems), and acquired at 1 kHz.

### Tissue preparation, immunofluorescence, and *in situ* hybridization

Mice were transcardially perfused with 0.1 M PBS, followed by 4% paraformaldehyde (PFA, Electron Microscopy Sciences). Brains were dissected out and post-fixed in 4% PFA overnight (16-20h) at 4°C. Tissue was either embedded in 2.5% agarose and vibratome sectioned and frozen in cryostorage solution at –20°C (for *in situ* hybridization) or cryoprotected in 30% sucrose, embedded in tissue freezing medium (Tissue Tek, OCT) and then cryo-sectioned. For GFP and mCherry stainings, the brainstem was sectioned coronally at 35 μm on a freezing microtome. Free-floating sections were stored in PBS. For immunostaining, serial sections were mounted on glass slides, washed in PBS (3x), and blocked in 5% normal donkey serum (NDS) with 0.2% Triton X-100 in PBS for 1 hour at room temperature (RT). Sections were incubated with primary antibody overnight at 4°C, washed in PBS (3x), incubated with secondary antibody, and cover slipped with mounting medium (ProLong^TM^ Gold Antifade, Invitrogen P36930). For MOR staining, we followed reference 36: briefly, the brain was cryo-sectioned at 25 µm and washed with PBS then blocked with PBS containing 0.5% TritonX-100, 1 mM NaN_3_, and 5% NDS. Sections were then incubated overnight at RT in PBS with 0.5% TritonX-100, 1 mM NaN_3_, and 5% NDS with primary antibody. Then washed in PBS, incubated with secondary antibody, and cover slipped. We used the following primary antibodies: chicken anti-GFP (Aves Lab GFP-1020, 1:1000); rabbit anti-DsRed (Takara Bio 632496, 1:1000); rat anti-mCherry (Invitrogen M11217, 1:500); rabbit anti-MOR (ImmunoStar 24216, 1:6000); goat anti-ChAT (Millipore AB144P, 1:1000); rabbit anti-HA (Chromotek) and species-matched donkey secondary antibodies (1:500) conjugated with Alexa Fluor 488 (anti-chicken, Jackson ImmunoResearch Laboratories Inc. 703-545-155; anti-rabbit, Invitrogen A21206); Alexa Fluor 546 (anti-rabbit, Invitrogen A10040); Alexa Fluor 555 (anti-rat, Invitrogen A48270); Alexa Fluor 568 (anti-rabbit, Invitrogen A10042); Alexa Fluor 647 (anti-goat, Invitrogen A21447). Combined immunofluorescence single molecule *in situ* hybridization (RNAscope^TM^, Advanced Cell Diagnostics/Bio-Techne) was carried out using a two-step protocol. RNAscope^TM^ was performed according to manufacturer’s instructions with minor modification for tissue preparation for antigen retrieval: the defrosted 50 µm-thick vibratome sections were washed in PBS for 5 times, mounted on Fisher Brand Superfrost Plus slides, incubated in the 60°C HybEZ oven for 25 min, post fix with 4% PFA for 15 min, washed in distilled water (3x), incubated with H_2_O_2_ for 10 min, washed in distilled water (3x), incubated in Target Retrieval Reagent at 90°C water bath, washed in distilled water (3x), and submitted for hybridization with the designated probes. We used Multiplex Fluorescent Reagent Kit v2 (ACD 323270) with TSA Vivid Dyes (TSA Vivid 650) and Opal^TM^ Polaris 780 Reagent Pack (Akoya FP1501001KT), and the following probes: RNAscope®Probe Mm-Oprm1 (ACD 315841), Mm-Slc17a6-C2 (ACD 319171-C2)-Mm-Slc32a1-C3 (ACD 319191-C3). After the completion of RNAscope, the sections were briefly washed in PBS and re-blocked for 1 h, followed by incubating with primary antibodies (chicken anti-GFP, rat anti-mCherry, or rat anti-HA) overnight at 4°C. The following day the sections were washed in PBS and incubated with secondary antibodies (donkey anti-chicken Alexa Fluor 488 and donkey anti-rat Alexa Fluor 555) with DAPI (Invitrogen D1306, 1:1000 of 5 mg/mL) for 2hr at RT. The sections were then cover slipped, cured overnight, and subjected for imaging.

### Imaging and Quantification

Zeiss Axio Observer 7 with Apotome 3 Structured Illumination Microscope (SIM) was used to acquire images from our region of interest (ROI). The following objectives were used: EC Plan-Neofluar 10x/0.30; Objective PApo 20x/0.8; Plan-Apochromat 63x/1.40 Oil DIC M27. All acquired raw images were processed using Fiji/ImageJ^37^ and are presented as maximum intensity z-stack projections. Quantification of rabies tracing studies were done from the ROI images taken with 63x objective by counting cells in the preBötC or BötC area across five serial brainstem sections along the anterior-posterior axis of the ventrolateral brainstem. The approximate coordinates correspond as follows: caudal preBötC (Bregma -6.8mm), mid preBötC (bregma -6.6mm, at the level of semi-compact NA), rostral preBötC (bregma -6.4mm), caudal BötC (bregma -6.2mm, at the level of compact NA), rostral BötC (bregma -6.0mm).

### Optotagging *in vivo* neural recording

Mice were lightly anesthetized with isoflurane (0.8– 1.0%) and maintained at a breathing rate of 2–3 Hz throughout the recording session. Airflow and diaphragm EMG were recorded continuously. In vivo multiunit neural data were recorded using a 64-channel silicon probe (Cambridge Neurotech H10, 2 shanks x 32 channels) coupled to a 100-μm optical fiber with a sharpened edge for combined electrophysiology and optogenetics. Electrical signals were amplified and digitized by an Intan C3315 headstage connected to an Intan RHX acquisition system at a sampling rate of 25 kHz. Each experiment began with a 30-minute baseline recording period prior to any experimental manipulation. Respiratory activity was monitored continuously via a differential pressure sensor measuring airflow and diaphragm electromyography (EMG) recorded via Teflon-coated silver-wire electrodes hooked directly onto the diaphragm, both acquired simultaneously with neural signals. For optotagging, brief square-light pulses of 2, 5, and 10-ms duration were delivered 100 times (0.4Hz rate) each to confirm light-evoked responses in recorded units. Single units with first spike occurring withing the first 10-ms of light onset with a probability above 75% across trials were deemed “tagged”.

### Spike sorting and supervised Rayleigh classification

All neural data were spike-sorted using Kilosort 4 and manually curated using Phy. Quality control metrics were applied to remove duplicate spikes, electrical artifacts, and putative multi-unit activity, including inter-spike interval violation rate below 2%, presence ratio above 85%, and amplitude cutoff thresholding. Units passing all quality control criteria were classified as single units and included in subsequent analyses. Single units were then classified by their respiratory phase preference using the Rayleigh test for circular uniformity (*p < 0.05). Spike times were assigned a respiratory phase (0 to 2π) by linear interpolation within each breath cycle, where 0 and 2π correspond to inspiration onset (I-on), π corresponds to expiration onset (I-off) as detected by the upward zero-crossing of the airflow signal between the inspiratory trough and expiratory peak. The inspiratory fraction of each breath was estimated from the spirometer zero-crossing and used to normalize the inspiratory (0 to π) and expiratory (π to 2π) phases separately across breaths of variable duration. Units were classified as Inspiratory (Insp), Expiratory (Exp), Mixed, or Neither based on whether the Rayleigh test reached significance and the preferred phase fell in the inspiratory or expiratory half-cycle. Each unit was then manually inspected to ensure each unit was properly assigned.

### Principal Component Analysis of Breath Metrics

Six per-breath metrics (peak-to-peak amplitude, inspiratory peak flow, inspiratory duration, expiratory duration, total breath duration, and inspiratory-to-expiratory ratio) were extracted from all breaths during the laser stimulation period and the 40 breaths preceding laser onset. All metrics were z-scored prior to analysis to account for differences in scale and units. PCA was performed on the pooled breath matrix using MATLAB’s built-in pca function. Failed breaths were classified using two independent criteria applied in separate analyses. In the amplitude-based analysis, breaths with peak inspiratory flow more than 2 (or 3) standard deviations below the pre-laser mean were classified as failed. In the expiratory duration-based analysis, breaths with expiratory duration more than 2 (or 3) standard deviations below the pre-laser mean were classified as failed.

### Optoinhibition combined with *in vivo* neural recordings

Mice were lightly anesthetized with isoflurane (0.8–1.0%) and maintained at a breathing rate of 2–3 Hz throughout the recording session. Airflow and diaphragm EMG were recorded continuously. For optoinhibition experiments combined with high-density silicon neural probe recordings, ramped light pulses (ramp-up/down time: 1sec) of 3 to 15 seconds duration were delivered across multiple trials to inhibit target neuronal populations during ongoing respiratory activity. To quantify population-level firing rate profiles across light-delivery trials, spike counts for inspiratory and expiratory unit populations categorized by supervised Rayleigh classification were accumulated separately. Population-level firing rate profiles were computed using 16 phase bins (22.5° per bin), which is stable given the large number of spikes accumulated across all units and breath cycles at the population level.

### Unsupervised hierarchical clustering-based unit classification

To independently validate the supervised Rayleigh classification and characterize laser-induced changes across all recorded units without a priori assumptions, we performed unsupervised hierarchical clustering on single-unit firing rate profiles. For each unit in each experiment, dwell-time corrected firing rate profiles were computed across 6 equal phase bins (60° per bin) for three conditions: pre-laser breaths, successful laser breaths, and failed laser breaths. All profiles were normalized to each unit’s own pre-laser maximum firing rate so that values greater than 1.0 indicate firing above the unit’s own baseline peak. Within each experiment, pre-laser profiles were z-scored across units to remove experiment-specific baseline differences before pooling across animals. Units with fewer than 10 spikes during the pre-laser period were excluded, as were units whose firing rate during the laser period fell below 10% of their pre-laser rate (silenced units). Feature matrices from all experiments were concatenated to form a pooled matrix of 395 units × 6 phase bins. Single-unit clustering used 6 phase bins (60° per bin) to ensure stable per-unit rate estimates, since individual units with low firing rates produce unreliable profiles at finer bin resolutions due to sparse spike counts per bin. Clustering was performed on the pre-laser profiles using Ward linkage on Euclidean distances, which groups units by their baseline respiratory tuning identity. The number of clusters was selected by maximizing the mean silhouette score across k=2 to k=8 (optimal k=6). Clusters were ordered from highest to lowest inspiratory phase mean firing rate.

### Phase-resolved firing rate profiles for each cluster group

Firing rate profiles were constructed for each single unit across three breath conditions: pre-laser, successful laser, and failed laser breaths, using the phase-resolved spike rates computed during hierarchical clustering (6 phase bins, 0 to 2π). For each unit, the pre-laser firing rate profile was min-max normalized so that its minimum and maximum values were mapped to 0 and 1, respectively. The successful and failed profiles of the same unit were then normalized using the identical pre-laser minimum and maximum, such that values of 0 and 1 correspond to that unit’s pre-laser trough and peak firing rate. This normalization allows direct comparison of firing rate modulation across conditions relative to each unit’s pre-laser dynamic range. Units were grouped by cluster identity (Clusters 1–3, inspiratory-preferring; Clusters 5–6, expiratory-preferring), and the mean ± SEM of the normalized firing rate profiles was computed across all units within each group. To identify phase bins with significant differences between pre-laser and failed breath firing rates (Extended Data figure 10), paired t-tests were performed at each phase bin, and p-values were corrected for multiple comparisons using the Benjamini-Hochberg false discovery rate procedure (α = 0.05).

### Inspiratory- and Expiratory-Phase Fold Change Quantification

To quantify the degree to which each cluster population elevated or reduced its firing during the inspiratory or expiratory phase of failed breaths, we computed the fold change in phase-specific firing rate per experiment as the ratio of mean firing rate during the respective phase of failed breaths to that of pre-laser breaths, averaged across all single units within each cluster. Group-level fold changes are reported as mean ± SEM across experiments. A one-sample t-test against a null value of 1.0 was used to test whether fold changes differed significantly from no change (figure 5).

## Statistics

All statistical analyses were performed using built-in MATLAB functions or GraphPad Prism v.9.0. Statistical details of the experiments are reported in the relevant figure legends.

## Data availability

All data generated or analyzed in this study are included in the manuscript and its accompanying source data. Reagents are available upon request.

## Code availability

Custom codes are available on the Yackle Lab Github or by request.

## Notes

### Competing Interest Statement

The authors have declared no competing interest.

### Funding

- NIH, NIDA: R01DA054954-01A1
- NIH, NHLBI: R01HL171912-01A1
- Klingenstein-Simons Foundation: Fellowship Award in Neuroscience

